# Fibrosis Apical to the Cochlear Implant Electrode Tip: Implications for Revision Surgery

**DOI:** 10.64898/2026.12.14.774037

**Authors:** Patrik P. Brunner, Jai K. Khurana, Abbie K. Hall, Gunesh P. Rajan, Alicia M. Quesnel

## Abstract

**Objective:** Preserved patency of the cochlear scalae is a precondition for successful revision cochlear implant surgery. With evolving electrode designs, the use of longer arrays in revision surgery might be limited by apical new tissue formation. This study quantifies new tissue formation surrounding the electrode’s tip in three-dimensional reconstructed cochlea, combining histological and micro-computed-tomography (µCT)-based segmentation to characterize insertion trauma patterns and their influence on new apical fibrosis.

**Methods:** Twenty-nine human temporal bones from the Massachusetts Eye and Ear Temporal Bone Collection were three-dimensionally reconstructed from digitized histological sections and postmortem µCT. New tissue formation was quantified within a 4 mm segment surrounding the electrode tip via virtual re-sectioning perpendicular to the cochlear duct. Trauma patterns were assessed histologically.

**Results:** Three cases (10%) had fibrosis occupying more than 50% of the segmented volumes surrounding the electrode tip. In 8 cases (28%), fibrosis extended beyond 2mm apical to the electrode tip, though in small relative volumes. Spiral ligament perforation was significantly associated with greater apical new tissue formation than those without perforation (median 17.7% vs. 1.01%, U= 40.5, p (adjusted) = 0.021, r=-0.50).

**Conclusion:** Apical new tissue formation following cochlear implantation is limited despite high rates of insertional trauma and does not provide evidence against the use of longer electrode arrays in revision surgery. However, spiral ligament perforation may contribute to increased apical fibrosis.

## Introduction

Since its introduction as a hearing rehabilitation option, the indications for cochlear implantation (CI) have changed dramatically. The patient population has expanded to include 7 month old infants and patients with residual hearing[1], [2]. Additionally, advances in surgical techniques and electrode design have resulted in a wide range of CIs currently in use, from devices implanted decades ago to newer, recently developed implants. Consequently, today’s CI patient population is heterogenous, comprised of a variety of electrode designs and surgical procedures.

As the patient population having undergone CI surgery is aging, implant failure continues to be an indication for revision surgery. In these revisions, newly implanted arrays may have different dimensions and lengths than the originally implanted arrays[3], [4]. Furthermore, with increasing age and reduced residual hearing, patients might opt for a longer electrode to regain hearing in the lower frequencies[5], which is only possible with preserved patency of the cochlear lumen in the apex and limited new tissue formation surrounding the electrode tip[5].

As CI surgery is an inherently traumatic procedure involving inner ear structures, cochlear patency, in particular patency of the scala tympani, might be decreased through new bone and fibrous tissue formation. While ossification is associated with localized damage to structures occurring during the insertion, fibrosis might be attributed to a secondary “hit” associated inflammatory processes and foreign body reaction[6], [7], [8], [9], [10].

Understanding the possible obstacles in revision CI surgery is crucial. While new tissue formation at the surgical entrance site and in the basal turn are well characterized in previous studies, fibrous tissue formation at the electrode tip and toward the cochlear apex are less understood. In all cases analyzed in a study by Seyyedi and Nadol [11,12], a fibrous sheath surrounding the electrode array was described, with the amount of fibrosis decreasing toward the electrode tip. Danielian and Ishiyama [13] found that fibrosis extended to the electrode tip in 3D reconstructed cochleae while Geerardyn and Quesnel [14] observed fibrosis extending further than the electrode tip in some cases; however, neither study distinctly analyzed the tissue surrounding the electrode tip.

We present a comprehensive case series of three-dimensional reconstructed cochleae from histological sections, introducing a multimodal approach combining histological and CT-based segmentation and emphasizing analysis on insertion patterns influencing apical tissue formation.

## Material and Methods

This study was performed using digitized histological slides from the Massachusetts Eye and Ear Temporal Bone Collection. After harvesting, temporal bones were fixed in formalin, decalcified, dehydrated and embedded in celloidin following CI removal. The specimens were then sectioned at 20um. Every 10^th^ section was stained using haematoxylin/eosin, mounted and digitized (Aperio AT2 scanner, Leica).[15]

At the time of the study, the collection included 117 temporal bones from donors who underwent CI surgery. Cases embedded in araldite (n=40) were excluded because of its inherently poor histological preservation. The available clinical information of the remaining 77 specimens was retrieved from the local archive and screened for underlying conditions intrinsically associated with new tissue formation in CI surgery. Cases having undergone revision surgery or other otological and/or lateral skull base surgeries were excluded. The selection was further narrowed down excluding cases with insertion into the scala vestibuli and tip fold-over. The final case selection included 29 fully processed and digitized temporal bone specimens. For each of the specimens, demographics and implant type were noted (Figure 1).

**Figure 1:**
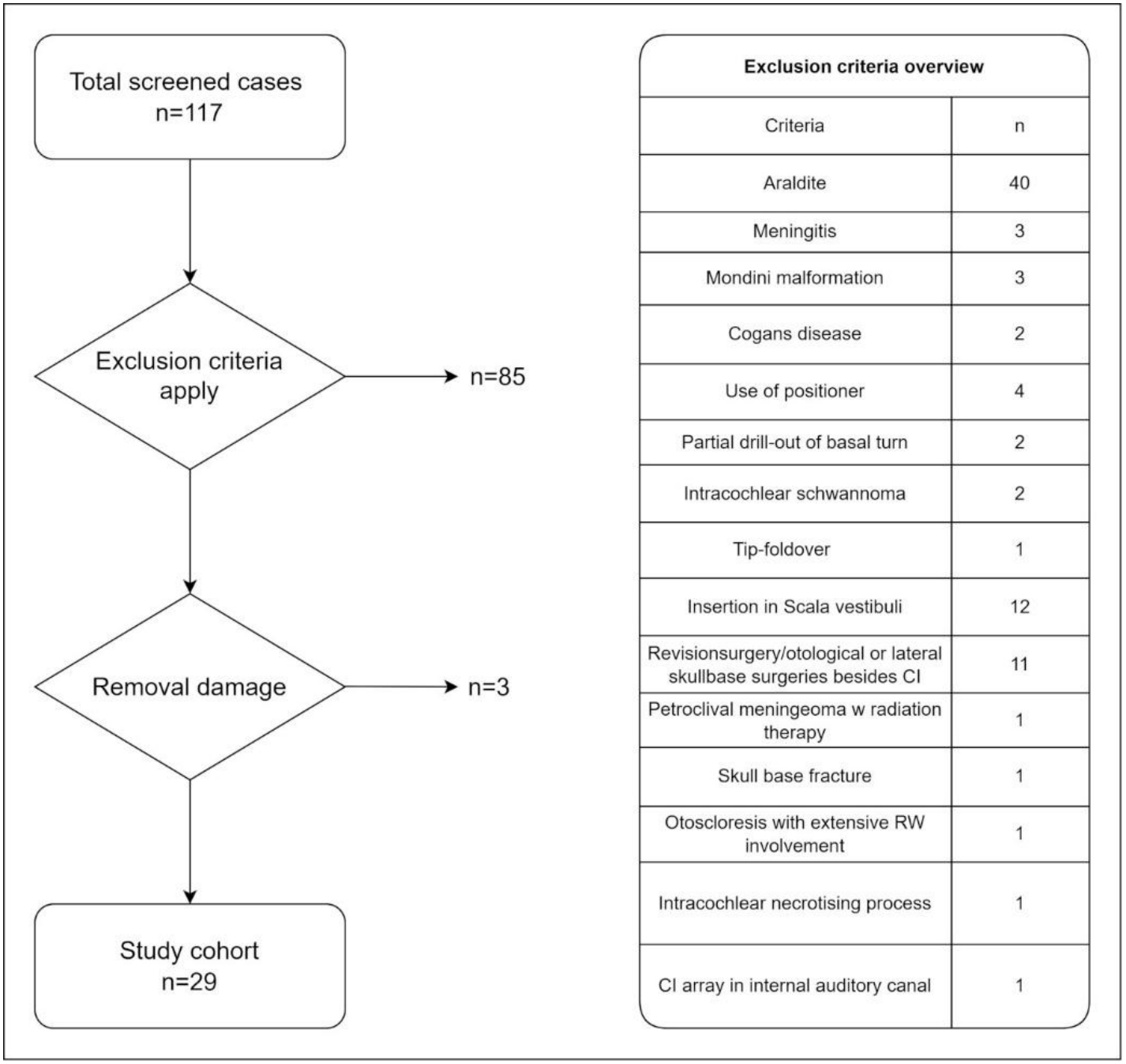
Detailed exclusion criteria

Using the digitized slides, every case was evaluated for insertional trauma using the Eshragi score[16]. In addition, spiral ligament perforation, osseous spiral lamina (OSL) fracture and scalar translocation were described for each case. Surgical approach was categorized histologically.

When no bony division between the insertion site and the round window could be identified, the approach was deemed as extended round window whereas an intact bony division was indicative of a cochleostomy. Pure round window insertion was defined by the preservation of the bony and endosteal structures surrounding the round window membrane.

Segmentation, 3D reconstruction, and volume calculations were performed using Amira 2024. This methodology has previously been described in-depth [14], [17], [18]. After alignment, every stained slide was examined and manual segmentation was performed to delineate ST/SV fibrosis, ST/SV bone, ST/SV/SM peri- and endolymph respectively, and electrode track. Fibrosis was labelled as dense when more than 50% of the analysed field was occupied by extracellular matrix (Figure 4 :A-B).

In cases where the fibrous sheath surrounding the former array location was absent and the former electrode tip location could not be established, postmortem conventional computed tomography (CT) or, where available, microCT imaging was used. Using thresholding, the electrode was segmented, and a mesh was generated. Rigid transformation for initial alignment of the electrode mesh to the electrode-track mesh derived from histological segmentation was performed. To address geometrical differences in the reconstruction from histology and CT a limited nonlinear continuous deformation was performed. For this, two-point landmarks at corresponding sites of the electrode tract and the CI mesh were placed. The flow method provided by Amira was then used to create a deformation field following the vector between the landmark points. This allows a continuous deformation of the CI mesh addressing the slope differences in-between the CT derived segmentation and reconstruction from histology. Using the generate label field- and arithmetic tools provided by Amira, a label field obtained from the deformed CI mesh could be superposed to the histology slides, allowing an approximation of the electrode tip localization to identify the region of interest surrounding the former tip position (Figure 2: A-D).

**Figure 2:**
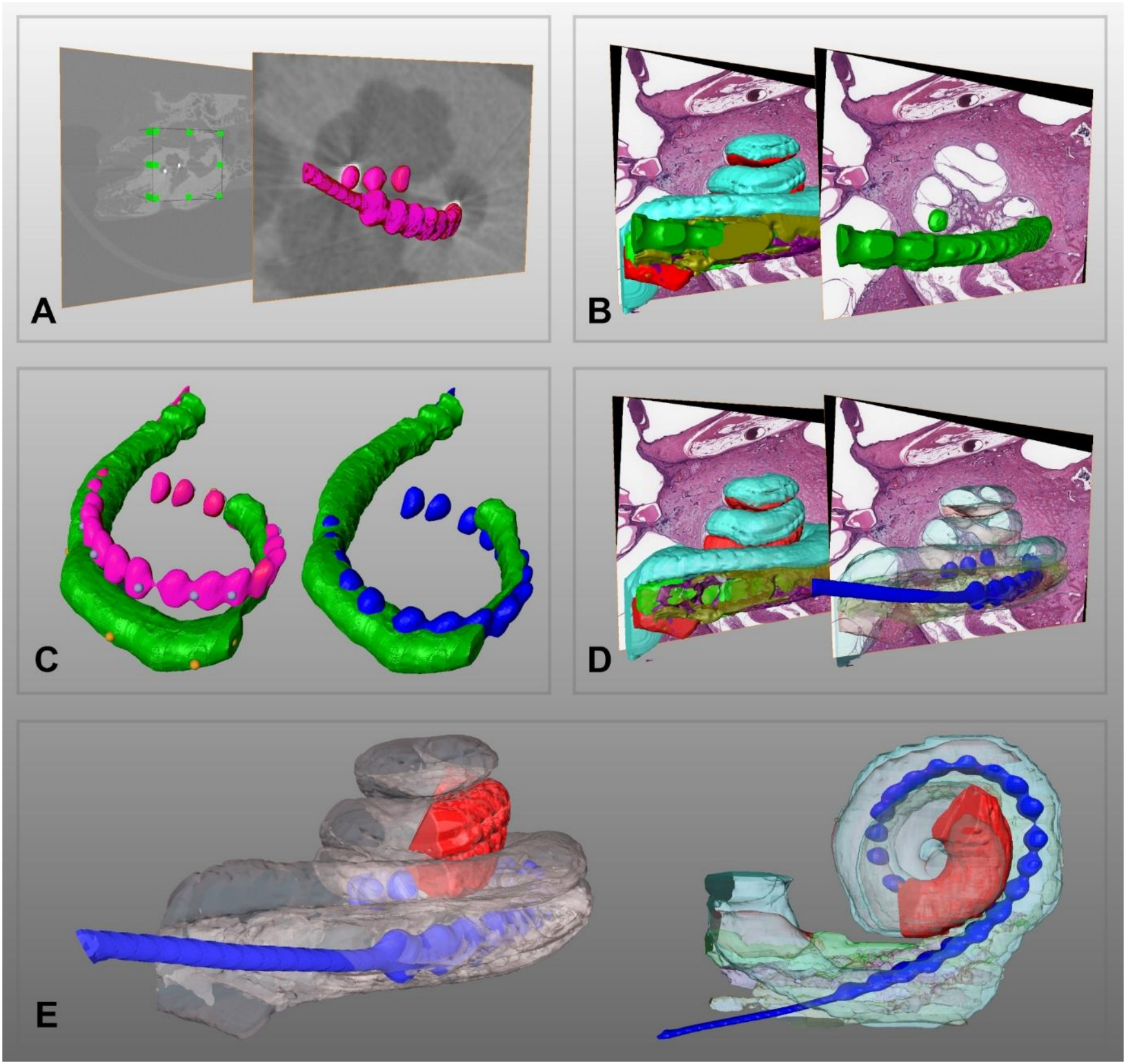
A: Cropping and segmentation of CI electrode array from postmortem microCT. B: Segmentation, 3D reconstruction and isolation of the electrode path derived from histology. C: left rigid transformation, right non-rigid, continuous deformation of the CT derived electrode mesh. D: digital “re-insertion” of transformed CI electrode to approximate the former tip location. E: 4mm area surrounding the electrode tip.

After completing segmentation, the 9 intervening slides between stained sections were interpolated and a 3D surface was generated. Using a custom script in Amira, the 3D reconstruction was re-sectioned every 200um perpendicularly to a basis spline (B-spline) following the organ of Corti and all volumes in the intersection areas were calculated. The apical tip fibrosis was quantified using the custom Amira script to slice the cochlea perpendicular to the cochlear duct, 2mm before the electrode tip and 2mm after the electrode type. This yielded a 4mm segment for analysis (Figure 2: E). A modified Greenwood function was used for frequency mapping of the data.[19]

Statistical analysis was performed using R version 4.6.1. Given the small sample size and non-parametric characteristic of our data, group comparisons were performed with two-sided Mann-Whitney U test. P-values are described as raw and adjusted for multiple testing by Benjamini-Hochberg procedure.

## Results

### Cohort Demographics

29 cochleae from 27 donors were analyzed. Three different brands (Cochlear, Advanced Bionics, MED EL) and 12 different model types are represented, with pre-curved array design in 12 (42%) and straight arrays in 17 (58%) cases. Surgical approach was extended round window in 20, cochleostomy in 8 cases and one round window approach in 1 case. Surgeries took place between 1988 and 2017. Duration after implantation was available in 27 cases with a median of 7.9 years (1-10.3 years) (Table 1).

**Table 1:** Demographics and Characteristics, total n=29.

| **Sex** |  |  |
|---|---|---|
|  | Female | 12 |
|  | Male | 17 |
| **Duration of Implantation; median (IQR), months** |  |  |
|  |  | n=27*, 94 (77-136) |
| **Electrode Type** |  |  |
|  | Pre-Curved | 12 |
|  | Straight Wall | 17 |
| **Manufacturer** |  |  |
|  | MED-EL | 1 |
|  | Advanced-Bionics | 9 |
|  | Cochlear | 19 |
| **Surgical Approach** |  |  |
|  | Round Window | 1 |
|  | Cochleostomy | 8 |
|  | Extended Round Window | 20 |

\*No data available in two cases

### Apical Fibrosis

The median case of our cohort showed no new tissue formation at the cochlear apex and new tissue formation was limited to the extent of the electrode, gradually decreasing towards the array’s tip (Figure 3). One case had fibrous tissue at the apex, without complete occlusion of the scala tympani (Figure 4, pre-curved electrode array). Fibrosis occupying more than 50% of the segmented volumes in the 4 mm surrounding the electrode tip was seen in 3 cases (straight arrays). In 28% (8 cases; 6 straight arrays, 2 pre-curved) fibrosis formation was found to extend beyond the predefined 2 mm apical intersection limit.

**Figure 3:**
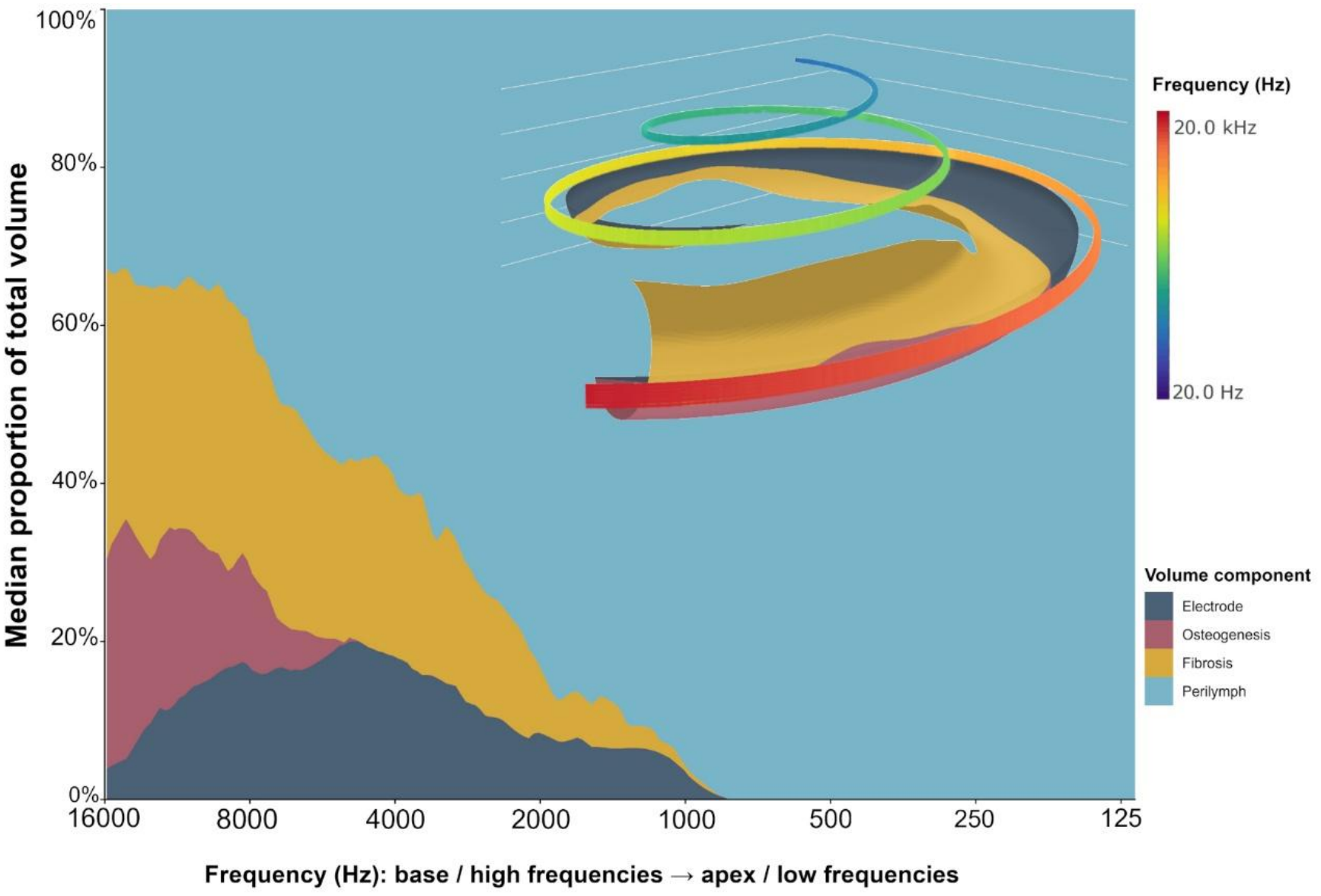
Illustration of the median distribution of segmented volumes along the calculated frequency spiral.

**Figure 4:**
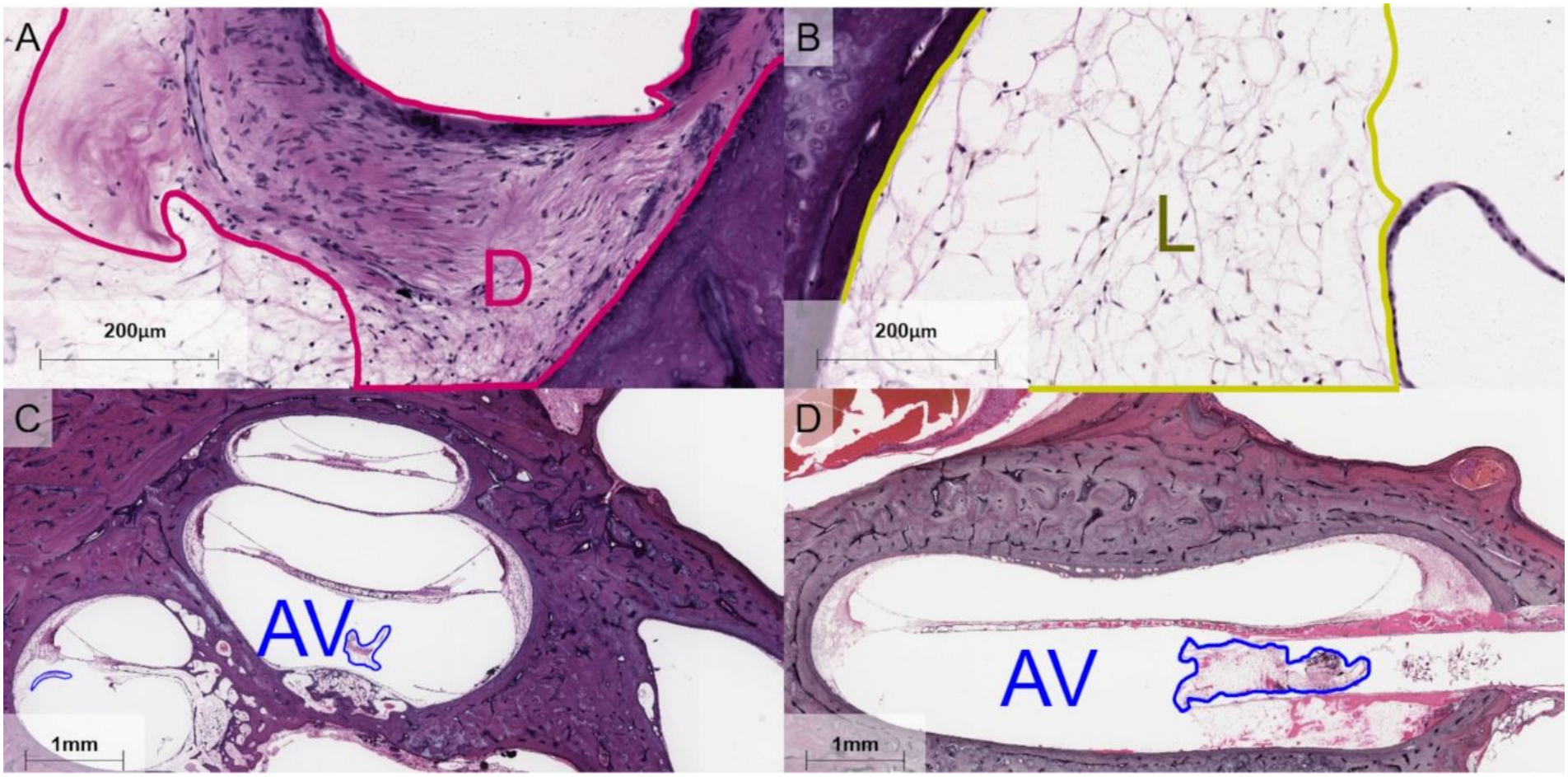
A: high density fibrous tissue (D). B: low density fibrous tissue (L). C: avulsed, partially missing fibrous sheath outlying the electrode array (AV). D: Avulsion and displacement of the fibrous sheath into the proximal electrode tract (AV).

### Insertion Trauma

Insertion trauma associated histological changes defined by an Eshragi score greater than 0 were observed in 28 cases, with a score of 4 seen in 22 cases (14 straight arrays, 8 pre-curved arrays). Scalar translocation was apparent in 18 cases (11 straight, 7 pre-curved), OSL fracture in 16 cases (6 straight, 8 pre-curved), and SL perforation in 17 cases (14 straight, 3 pre-curved) (Table 2). Mann Whitney U test showed significantly lower apical new tissue formation in the apical 4mm surrounding the tip in cases without SL perforation (median 1.01%, n=12), than those with SL perforation (median 17.7%, n=17, U= 40.5, z= -0,7, p (raw)= 0.007, p (BH)= 0.021, r=-0.50) (Figure 5). Neither OSL fracture nor scalar translocation showed a significant difference in apical new tissue formation (Mann Whitney U, p>.05).

**Table 2:** Insertional Trauma.

| **Trauma** | **Pre-Curved** | **Straight** |
|---|---|---|
| Osseous Spiral Lamina Fracture | 8 | 6 |
| Spiral Ligament Perforation | 3 | 14 |
| Scalar Translocation | 7 | 11 |

**Figure 5:**
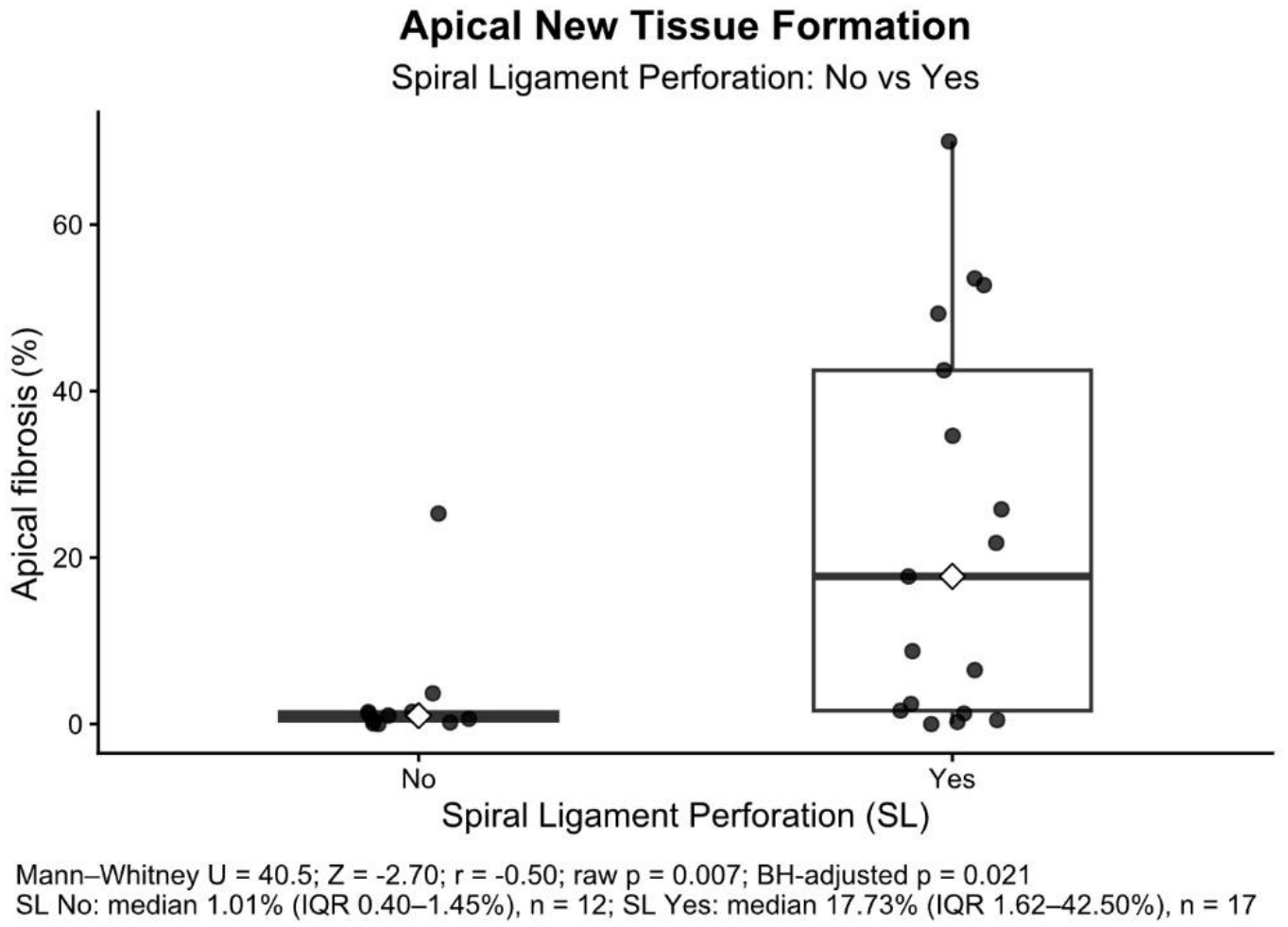
Spiral ligament perforation n/y and apical tissue formation

## Discussion

This study analyzed ossification and new fibrosis formation following cochlear implantation focusing on the region surrounding the electrode tip and its extent towards the apex. Surgeries spanned across three decades and multiple array designs from different manufacturers were included in the study. Our analysis and quantification of apical fibrosis showed fibrosis expanding more than 2mm apical to the electrode tip in 28% (n=8) of cases with preserved patency of the scalae in the majority of cases. In these 8 cases, the fibrosis is present as loose extracellular matrix and 3 of these cases (10%, 3 straight arrays; Cochlear/Nucleus 22, Advanced Bionics/1J, Cochlear/Hyprid S8) had more than 50% fibrotic occlusion of scala tympani, vestibuli and media.

With the exception of one case, fibrotic tissue volumes decreased toward the apex. The new tissue formation at the electrode tip consisted mainly of a thin fibrous sheath, as a manifestation of the foreign body reaction. This is consistent with prior findings [13], [20]. While this fibrous sheath outlining the electrode tract was found in all cases, it was present at the electrode tip in 10 cases. This might be attributed to avulsion of the fibrotic sheath during removal of the electrode (Figure 4). If present, this fibrotic sheath fully outlined the electrode tip’s former position. Given that the majority of the surgeries were performed prior to the introduction of slim, flexible less traumatic arrays and soft surgery techniques, it is remarkable, that the apical scala vestibuli, scala tympani, and the area surrounding the electrode tip are not occluded by fibrous tissue in most cases. Patients undergoing revision surgery should, accordingly, not be excluded from the choice of longer arrays, as there is no strong evidence of apical resistance due to new tissue formation. This is in accordance with published cases where longer arrays were used in revision surgery with preservation of residual hearing [21] Notably, data about electrode design should be collected and assessed prior to revision surgery.

In our collection, insertion associated trauma patterns were observed in all but one case. Notably, a strong association between increased apical fibrosis volumes and SL perforation was found, while there was no relation with OSL fractures. Geerardyn et al reported localized effects of OSL fracture on new bone formation, however, no such effect was found to be present on fibrosis or SL perforation. In the same study, whereas OSL fractures were localized closer to the insertion site, damage to the SL was found to be over longer distances and occurring between 90-161° [18]. Further, fibrosis volumes after CI surgery generally decrease from base to apex[18], [22] It is thus possible, that a limited localized effect promoting higher volumes of fibrosis surrounding the electrode tip and cochlear apex are due to damage to the spiral ligament. As 8 cases presented with new tissue formation apical to the electrode tip, though in very small relative volumes, the effect of the underlying process might propagate the new formation of fibrous tissues beyond the extent of the implant itself.

Importantly, the introduction of soft surgery techniques and new electrode designs in the last decade might have drastically changed the trauma patterns.[23], [24] Human temporal bone studies allow valuable insights into the pathology of the inner ear; however, they are based on post-mortem specimens. Consequently, the majority of CI donors in this study were implanted prior to current hearing preservation surgical techniques. Notably, there was a heterogenous group of pre-curved and straight electrodes, the majority of which are retired electrode designs. It is, nevertheless, to be expected that patients needing to undergo revision surgery are being represented by our cohort in the years to come.

Lastly, combining postmortem imaging and histology for morphological studies is a feasible approach and should be considered when the fibrous sheath surrounding the electrode is absent and cannot be used to mark the exact location of the electrode histologically.

### Limitations

Due to the need to remove the electrode prior to section celloidin embedded specimens, fibrotic tissue might be dislocated or extracted. This can lead to lower measured volumes. While the proposed method of combining CT and histological segmentation can help identify fibrotic tissue associated with direct proximity to the electrode from angular insertion depth perspective, the ground truth of localization cannot be reached. This is mainly due to geometrical differences in the reconstruction from histological slides. Additionally, only every 10^th^ section is stained with H&E and the alignment using the least-squares approach is an approximation of the ground truth. Secondly, thickness of sections may vary. As the microtome blade has to slide through tissue with different densities in the temporal bone, small deflections can occur leading to inhomogeneous thickness.[15]

## Conclusion

Apical tissue formation after CI is limited despite high intracochlear trauma. If present, fibrosis can extend beyond the electrode tip. Apical tissue formation might be associated with damage to the spiral ligament. Current findings do not provide evidence against the use of longer electrode arrays in revision cochlear implant surgery. Continued recruitment of CI recipients into temporal bone registries is warranted to close the knowledge gap regarding histopathological outcomes of newer electrode designs and hearing preservation surgical approaches.

## Acknowledgments

The authors acknowledge the generosity of the donors, whose contributions to the Temporal Bone Registry made this research possible

## Author Contributions

PPB: Conceptualization, case selection, histological assessment and segmentation, retrieval of clinical data, data analysis, original draft, writing. JKK: histological assessment and segmentation, retrieval of clinical data, writing. ABK: retrieval of clinical data, writing. GPR: Conceptualization, writing. AMQ: Conceptualization, writing, supervision.

## Statement of Ethics

Ethical approval for this study involving human temporal bones was granted by the Mass General Brigham Institutional Review Board (protocol no. 2021P001593). All archival temporal bone specimens were acquired in accordance with applicable ethical standards, with written informed consent obtained from the donors or their legal representatives.

## Data Availability

The raw data supporting the findings of this study are available upon request from the corresponding author.

## Bibliography

[1] D. M. Zeitler, S. M. Prentiss, S. A. Sydlowski, and C. C. Dunn, “American Cochlear Implant Alliance Task Force: Recommendations for Determining Cochlear Implant Candidacy in Adults,” Laryngoscope, vol. 134, no. S3, pp. S1–S14, Feb. 2024, doi: 10.1002/lary.30879.

[2] A. D. Warner-Czyz, J. T. Roland, D. Thomas, K. Uhler, and L. Zombek, “American Cochlear Implant Alliance Task Force Guidelines for Determining Cochlear Implant Candidacy in Children,” Ear Hear., vol. 43, no. 2, pp. 268–282, Mar. 2022, doi: 10.1097/AUD.0000000000001087.

[3] J. T. Wang, A. Y. Wang, C. Psarros, and M. Da Cruz, “Rates of revision and device failure in cochlear implant surgery: A 30-year experience,” Laryngoscope, vol. 124, no. 10, pp. 2393–2399, Oct. 2014, doi: 10.1002/lary.24649.

[4] N. S. Andresen et al., “Cochlear Implant Revisions over Three Decades of Experience,” Otology and Neurotology, vol. 44, no. 6, pp. 555–562, Jul. 2023, doi: 10.1097/MAO.0000000000003910.

[5] M. L. Carlson, D. J. Archibald, R. H. Gifford, C. L. W. Driscoll, and C. W. Beatty, “Reimplantation with a conventional length electrode following residual hearing loss in four hybrid implant recipients,” Aug. 2012. doi: 10.1179/1754762811Y.0000000003.

[6] P. M. M. C. Li, M. A. Somdas, D. K. Eddington, and J. B. Nadol, “Analysis of Intracochlear New Bone and Fibrous Tissue Formation in Human Subjects with Cochlear Implants,” Annals of Otology, Rhinology & Laryngology, vol. 116, no. 10, pp. 731–738, Oct. 2007, doi: 10.1177/000348940711601004.

[7] J. T. O’Malley, B. J. Burgess, D. Galler, and J. B. Nadol, “Foreign body response to silicone in cochlear implant electrodes in the human,” Otology and Neurotology, vol. 38, no. 7, pp. 970–977, 2017, doi: 10.1097/MAO.0000000000001454.

[8] C. M. Prêle et al., “Understanding the Mechanisms Driving Fibrosis Following Cochlear Implantation—Lessons from Other Tissues,” Dec. 01, 2025, Multidisciplinary Digital Publishing Institute (MDPI). doi: 10.3390/cells14231924.

[9] J. B. Nadol and J.-Y. Shiao, “Updates in Cochlear Implantation,” 2000.

[10] W. Crohan and G. P. Rajan, “Structure Preservation of the Inner Ear in Cochlear Implantation,” in Cochlear Implants, Singapore: Springer Nature Singapore, 2022, pp. 363–385. doi: 10.1007/978-981-19-0452-3_18.

[11] J. B. Nadol and D. K. Eddington, “Histologic Evaluation of the Tissue Seal and Biologic Response Around Cochlear Implant Electrodes in the Human,” Otology & Neurotology, vol. 25, no. 3, pp. 257–262, May 2004, doi: 10.1097/00129492-200405000-00010.

[12] M. Seyyedi and J. B. Nadol, “Intracochlear Inflammatory Response to Cochlear Implant Electrodes in Humans,” Otology & Neurotology, vol. 35, no. 9, pp. 1545–1551, Oct. 2014, doi: 10.1097/MAO.0000000000000540.

[13] A. Danielian, G. Ishiyama, I. A. Lopez, and A. Ishiyama, “Predictors of Fibrotic and Bone Tissue Formation With 3-D Reconstructions of Post-implantation Human Temporal Bones,” Otology and Neurotology, vol. 42, no. 7, pp. E942–E948, Aug. 2021, doi: 10.1097/MAO.0000000000003106.

[14] A. Geerardyn et al., “Three-dimensional quantification of fibrosis and ossification after cochlear implantation via virtual re-sectioning: Potential implications for residual hearing,” Hear. Res., vol. 428, Feb. 2023, doi: 10.1016/j.heares.2022.108681.

[15] Merchant SN and Nadol JB Jr, “Methods of removal, preparation, and study.,” in Schuknecht’s Pathology of the Ear, 3rd ed., People’s medical publishing house Co., Ltd (PMPH), 2010, pp. 3–52.

[16] A. A. Eshraghi, N. W. Yang, and T. J. Balkany, “Comparative Study of Cochlear Damage With Three Perimodiolar Electrode Designs,” Laryngoscope, vol. 113, no. 3, pp. 415–419, Mar. 2003, doi: 10.1097/00005537-200303000-00005.

[17] A. Geerardyn et al., “Human Histology after Structure Preservation Cochlear Implantation via Round Window Insertion,” Laryngoscope, vol. 134, no. 2, pp. 945–953, Feb. 2024, doi: 10.1002/lary.30900.

[18] A. Geerardyn, M. Zhu, N. Verhaert, and A. M. Quesnel, “Intracochlear Trauma and Local Ossification Patterns Differ between Straight and Precurved Cochlear Implant Electrodes,” Otology and Neurotology, vol. 45, no. 3, pp. 245–255, Mar. 2024, doi: 10.1097/MAO.0000000000004102.

[19] D. D. Greenwood, “A cochlear frequency-position function for several species—29 years later,” J. Acoust. Soc. Am., vol. 87, no. 6, pp. 2592–2605, Jun. 1990, doi: 10.1121/1.399052.

[20] R. Ishai, B. S. Herrmann, J. B. Nadol, and A. M. Quesnel, “The pattern and degree of capsular fibrous sheaths surrounding cochlear electrode arrays,” Hear. Res., vol. 348, pp. 44–53, May 2017, doi: 10.1016/j.heares.2017.02.012.

[21] Janitha Jayawardena, Jafri Kuthubutheen, and Gunesh Rajan, “Hearing Preservation and Hearing Improvement After Reimplantation of Pediatric and Adult Patients With Partial Deafness: A Retrospective Case Series Review,” 2012.

[22] J. N. Fayad, A. O. Makarem, and F. H. Linthicum, “Histopathologic assessment of fibrosis and new bone formation in implanted human temporal bones using 3D reconstruction,” Otolaryngology -Head and Neck Surgery, vol. 141, no. 2, pp. 247–252, Aug. 2009, doi: 10.1016/j.otohns.2009.03.031.

[23] C. Richard, J. N. Fayad, J. Doherty, and F. H. Linthicum, “Round Window Versus Cochleostomy Technique in Cochlear Implantation,” Otology & Neurotology, vol. 33, no. 7, pp. 1181–1187, Sep. 2012, doi: 10.1097/MAO.0b013e318263d56d.

[24] A. Ishiyama, G. Ishiyama, I. A. Lopez, and F. H. Linthicum, “Temporal Bone Histopathology of First-Generation Cochlear Implant Electrode Translocation,” Otology and Neurotology, vol. 40, no. 6, pp. E581–E591, Jul. 2019, doi: 10.1097/MAO.0000000000002247.

